# Lipid droplet accumulation alters mitotic mechanics and chromosome segregation by concentrating cytoplasmic proteins

**DOI:** 10.64898/2026.12.15.774297

**Authors:** Geng-Yuan Chen, Lawrence J. Dooling, Joanna S. Georgiou, Irena L. Ivanovska, Dennis E. Discher, Michael A. Lampson

**Author notes:** Department of Chemical and Biomolecular Engineering, University of Houston, Houston, TX, 77204.

## Abstract

Chromosome instability can arise from non-genetic physical constraints, but how intracellular structures impact mitosis remains unclear. Here, we test whether lipid droplet accumulation alters mitotic organization by reducing the cytoplasmic volume accessible to soluble proteins. In hepatoma cells, we show that lipid loading increases lipid droplet volume without expanding total mitotic cell volume, thereby concentrating free actin and tubulin. Cortical actin and spindle microtubules increase but are reversed by expansion of cytoplasmic volume. Lipid loading also increases cortical tension and anaphase chromosome segregation errors. Finally, lipid loading increases anaphase errors and chromosome loss measured with a chromosome reporter in osteosarcoma cells. We propose that cytoskeletal polymerization driven by the excluded volume of accumulated lipid droplets has two consequences for cancer cell division: increased cortical actomyosin contractility helps mitotic cells divide against mechanical resistance imposed by their tissue environment, but excess microtubule spindle assembly promotes chromosome instability.

**Summary Statement:** Lipid droplets reduce the space available to soluble proteins in dividing cells. The increased protein concentrations increase cell surface tension and promote chromosome segregation errors.

## Introduction

Cancer cells evolve through genomic variation, and chromosome instability provides a major source of this variation (1). Chromosome instability commonly arises from mitotic chromosome segregation errors, generating both numerical abnormalities (aneuploidy) and structural abnormalities through chromosome fragmentation and rearrangement in micronuclei (2, 3). Although chromosome instability can promote tumor evolution, excessive instability compromises cell fitness (4-6). Aneuploidy perturbs proteome stoichiometry because gene expression commonly scales with chromosome copy number (7, 8). Chromosomes in micronuclei can undergo defective replication and repair and activate cytoplasmic DNA sensing pathways (2, 9, 10).

Genetic defects are well-established drivers of chromosome instability, but non-genetic physical constraints can also compromise genome maintenance. Tumors experience altered mechanical environments, including matrix stiffening and spatial confinement (11-14). During interphase, confinement can deform the nucleus and trigger nuclear-envelope rupture and DNA damage responses (15-17). During mitosis, cells reduce adhesion, increase actomyosin contractility, and swell as they round to create space for bipolar spindle assembly (18-21). Restricting this space increases multipolar spindle formation (22, 23), which in turn favor erroneous kinetochore-microtubule attachments and chromosome missegregation (24, 25). Thus, external physical constraints can promote chromosome instability by disrupting mitotic geometry and attachment fidelity.

Intracellular constraints are less understood. Large structures can physically obstruct chromosome movement or cytokinesis, and expansion of endomembranes can interfere with chromosome dynamics in mitosis (26-28). Lipid droplets provide a distinct type of intracellular constraint: their neutral lipid cores exclude most soluble cytoplasmic proteins, while only a specialized subset of proteins associates with the phospholipid monolayer (29). Consequently, lipid droplet accumulation can reduce the cytoplasmic volume accessible to soluble proteins without a proportional increase in total cell volume (30). This volume exclusion should increase soluble protein concentrations in the cytoplasm, potentially disrupting cellular processes that are sensitive to changes in protein concentrations. Here we focus on cytoskeletal assembly, as actin and tubulin dynamics are highly concentration dependent (31, 32). Mitotic mechanics depend on both actin and microtubule dynamics, but it is unclear whether mitosis is affected by concentration changes due to volume exclusion by lipid droplets.

The liver provides a disease-relevant setting to test this possibility because hepatocytes accumulate lipid droplets during steatotic liver disease (30, 33) and can proliferate during homeostasis and tissue regeneration (34-36). We therefore used proliferative hepatoma cells to determine how lipid droplet accumulation changes the physical state of the mitotic cytoplasm. We show that lipid loading reduces accessible cytoplasmic volume and increases cytoplasmic protein concentration, including free actin and tubulin, leading to increased cortical actin and spindle microtubule assembly. We also show that lipid loading increases cortical tension and chromosome segregation errors. Finally, a chromosome reporter in non-liver cancer cells shows that lipid loading increases chromosome-loss events, extending the phenotype beyond a hepatocyte-derived cell line. Together, these findings identify accessible cytoplasmic volume as a physical variable linking lipid accumulation to mitotic mechanics and chromosome instability.

## Results

### Lipid loading reduces accessible cytoplasmic volume and increases total protein concentration in mitotic hepatoma cells

To study mitotic outcomes following lipid loading, we used the proliferative hepatoma cell line Huh7, which readily accumulates lipid droplets after fatty acid exposure (37). To induce lipid uptake, we treated cells with BSA and oleate, a relatively nonlipotoxic fatty acid (38) and the predominant monounsaturated fatty acid in the human diet (39). Specifically, we treated cells with 400 or 800 μM oleate, concentrations comparable to serum fatty acid levels reported in patients with obesity (40) and to those previously used to model lipid loading in primary human hepatocytes and Huh7 cells (30, 33). Oleate is incorporated into triacylglycerols in the endoplasmic reticulum, where neutral lipid accumulation drives lipid droplet biogenesis (29).

We first asked whether lipid droplet accumulation expands mitotic cells or instead displaces the cytoplasmic space available to other components. To measure mitotic cell volume and lipid droplet volume, we used actin staining to define cell boundaries and BODIPY to define lipid droplets (**Figure 1A**). Lipid droplet volume increases with oleate concentration, as expected, while cell volume remains relatively constant (**Figure 1B-C**). The increase in lipid droplet volume relative to cell volume is consistent with observations in primary human hepatocytes (30, 33). Because total mitotic cell volume remains largely unchanged, lipid droplet accumulation reduces the cytoplasmic volume accessible to soluble cytoplasmic proteins (**Figure 1D**). We used 800 μM oleate, in which lipid volume is approximately one-third of total cell volume, in subsequent Huh7 experiments unless otherwise specified.

**Figure 1.**
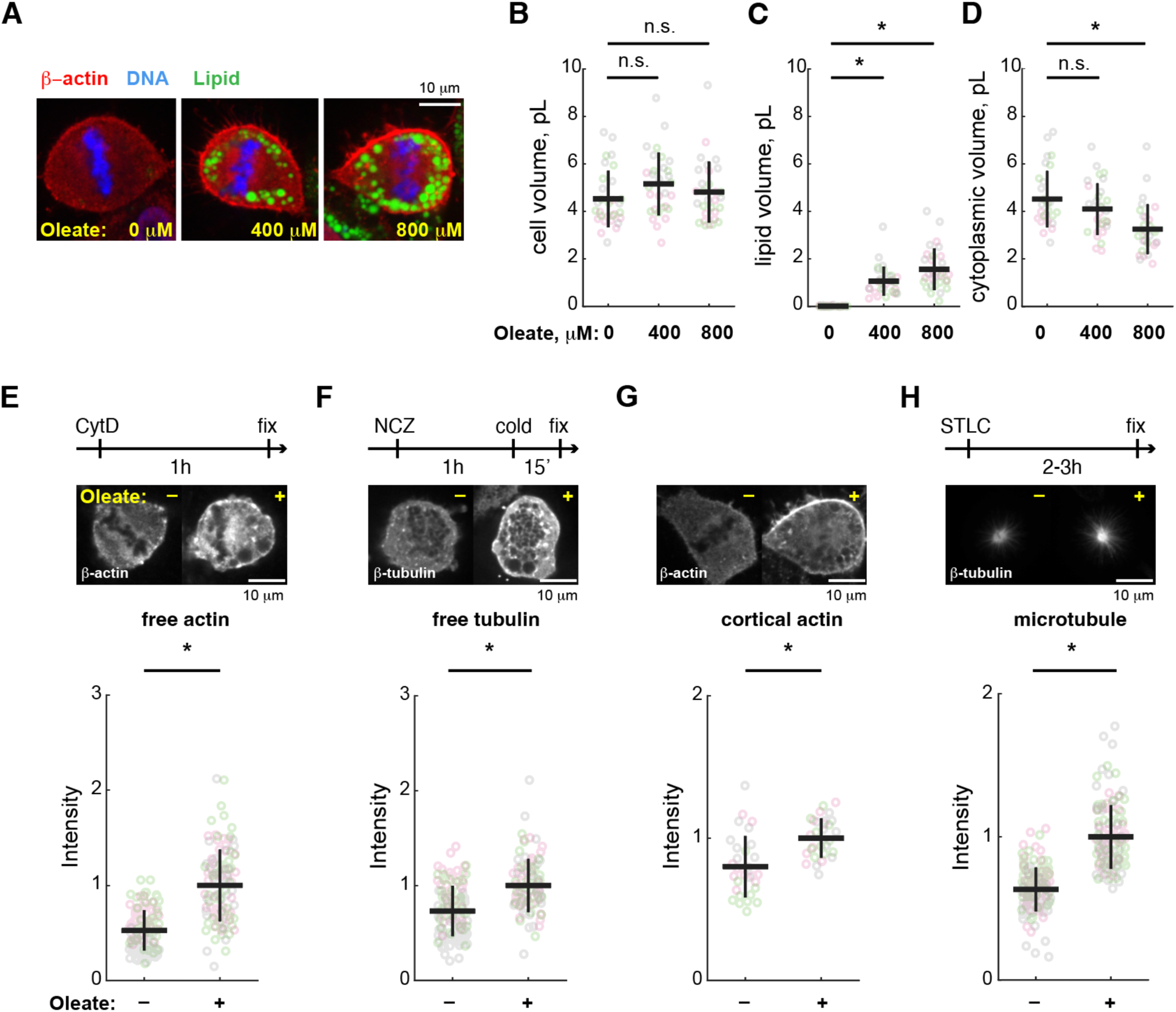
Lipid loading reduces accessible cytoplasmic volume, increases cytoskeletal protein concentrations, and promotes cytoskeletal assembly. **(A-D)** Huh7 cells were treated with the indicated oleate concentrations, then fixed and stained for DAPI, BODIPY, and β-actin to label DNA, lipid droplets, and the cell cortex, respectively. Images (A) show representative optical sections of mitotic cells. Volumes were measured for entire cells (B) or lipid droplets within each cell (C). Cytoplasmic volume was calculated as cell volume – lipid volume (D). Each dot represents a single cell (n=30 cells per condition, pooled from three independent experiments indicated by colors). (**E-G**) Experimental perturbations, representative images, and intensity measurements for cytoplasmic free actin (E), cytoplasmic free tubulin (F), cortical actin (G), and spindle microtubules (H) for mitotic Huh7 cells treated with or without 800 μM oleate. Representative images show optical sections (E-G) or mean-intensity projections of z-stacks (H). For intensity measurements, each dot represents a single cell (n=123, 113; 117, 94; 30, 30; 140, 127 cells for panels E-H, pooled from three independent experiments indicated by colors). To depolymerize polymers for free subunit concentration measurement, cells were treated with 1 μM cytochalasin D for 1 h (E), or 1 μg/mL nocodazole for 1 h, and cold shock for 15 min (F). Cortical actin images (G) were reanalyzed from A. For spindle microtubules (H), cells were treated with STLC to generate monopolar spindles. Intensities are plotted in arbitrary units, with the +oleate condition at 1.0 within each replicate. *P<0.05: two-tailed Student’s t-test. Lines: mean±SD.

Because the neutral lipid core excludes most soluble proteins (29), we predict that reducing accessible cytoplasmic volume increases protein concentration in the remaining cytoplasm. To test this prediction, we stained total protein in mitotic cells with fluorescently labeled N-hydroxysuccinimide ester (NHS-ester), which labels protein amine groups (**Figure S1A**). NHS-ester signal was relatively uniform throughout the cytoplasm but reduced over chromosomes and lipid droplets, consistent with lower protein abundance in these structures than in the accessible mitotic cytoplasm. We find that lipid loading increased cytoplasmic NHS-ester intensity, consistent with lipid droplet accumulation increasing cytoplasmic protein concentration through volume exclusion.

### Lipid loading increases cytoskeletal protein concentrations and promotes cytoskeletal assembly

Volume exclusion can change intracellular organization by increasing effective molecular concentrations and favoring macromolecular association (41, 42). Cytoskeletal polymers are particularly sensitive to concentration because their assembly is governed by mass action and critical concentration thresholds (31, 32). We therefore predict that lipid loading increases actin and tubulin concentrations, shifting their equilibrium toward polymer assembly.

To measure free actin and tubulin concentrations, we briefly depolymerized their respective polymers to minimize compensatory responses, such as autoregulation of tubulin mRNA by free tubulin (43). We then stained free cytoskeletal proteins and measured cytoplasmic fluorescence intensity as a proxy for free subunit concentration (**Figure 1E-F**). Lipid loading increases both free actin and tubulin signals, consistent with increased cytoskeletal protein concentrations. To determine whether these increases are accompanied by increased polymer assembly, we quantified cortical actin and spindle microtubules (**Figure 1G-H**). For microtubule measurements, we generated monopolar spindles by kinesin-5 inhibition to provide a standardized geometry that minimized variation in spindle size and shape. We find that lipid loading increases both cortical actin and spindle microtubule signals, indicating increased polymer abundance. Together, these results show that lipid loading increases both free cytoskeletal protein concentrations and polymer assembly.

We also examined aster regrowth after depolymerization (**Figure S1B**). Unlike steady-state polymer abundance, aster regrowth prior to steady-state measures how efficiently free tubulin assembles into new microtubules after depolymerization. Because regrowth requires cooperative nucleation followed by elongation through tubulin incorporation, modest changes in tubulin concentration can influence early aster formation (44, 45). For aster regrowth analysis, we used kinesin-5 inhibition to enrich mitotic cells and bring their centrosomes close together, followed by cold treatment to depolymerize microtubules. After rewarming, microtubule asters were allowed to regrow for 3 min. Control cells show limited regrowth, whereas lipid-loaded cells show substantially higher aster intensity around the centrosomes. Together, these findings indicate that lipid loading increases steady-state actin and tubulin polymer abundance as well as microtubule regrowth after depolymerization.

### Cytoplasmic dilution and actin depolymerization reduce cytoskeletal assembly in lipid-loaded cells

If lipid loading increases cytoskeletal assembly by concentrating proteins within a smaller accessible cytoplasmic volume, then cytoplasmic volume expansion should reverse this effect. We first transiently expanded lipid-loaded cells with hypotonic medium (0.5× Osm), which reduced cortical actin and spindle microtubule signals (**Figure 2A-B**), consistent with previous studies (46, 47). As a complementary approach to test whether volume expansion reverses the increase in microtubule polymer induced by lipid loading, we inhibited actin polymerization to reduce cortical contractility, which produces modest volume expansion in mitotic cells (18). We find that inhibiting actin polymerization with cytochalasin D in lipid-loaded cells reduces microtubule staining intensities by 35% (**Figure 2C**). Together, these findings are consistent with a model in which lipid loading increases cytoskeletal assembly through reduced cytoplasmic volume, and volume expansion shifts this equilibrium back toward reduced polymer abundance.

**Figure 2.**
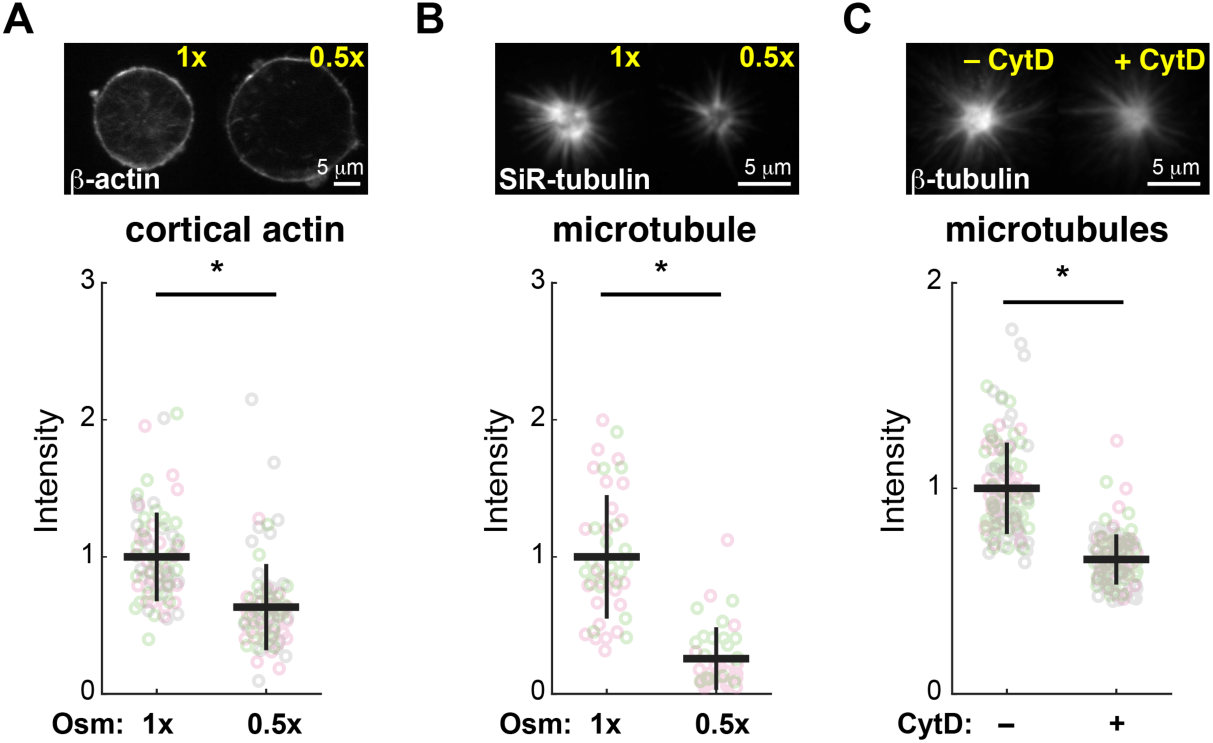
Cytoplasmic volume expansion reduces cytoskeletal assembly in lipid-loaded cells. **(A-B)** Lipid-loaded Huh7 cells were incubated in isotonic (1× Osm) or hypotonic (1:1 medium:water, 0.5× Osm) conditions. Representative images of mitotic cells show cortical actin (A) or spindle microtubules in cells treated with STLC (B). Each dot represents a single cell (n=83, 83; 44, 41 cells for panels A-B, pooled from 2-3 independent experiments indicated by colors). Representative images show optical sections from fixed cells (A) or mean-intensity projections of z-stacks in live cells (B), first in isotonic conditions and then in the same cells after hypotonic shock. Some cells detach during osmotic dilution, leading to a smaller sample size for 0.5× Osm. **(C)** Lipid-loaded Huh7 cells were treated with or without cytochalasin D to depolymerize actin. Representative images (mean-intensity projections of z-stacks) show spindle microtubules in mitotic cells treated with STLC to generate monopolar spindles. For intensity measurements, each dot represents a single cell (n=127 –CytD and 125 +CytD cells, pooled from three independent experiments indicated by colors), with the intensities of –CytD cells at 1.0 within each replicate. Data for –CytD cells were replotted from +Oleate cells in Figure 1H. *P<0.05: two-tailed Student’s t test. Lines: mean±SD.

### Lipid loading increases cortical tension in mitotic cells

Mitotic actomyosin contractility generates cortical tension that helps cells round against mechanical resistance and create space for spindle assembly (48). We therefore asked whether the increase in cortical actin induced by lipid loading (**Figure 1G**) is accompanied by a measurable change in whole-cell mechanics. To measure cortical tension, we enriched mitotic cells by kinesin-5 inhibition, aspirated cells into a micropipette, and quantified the critical pressure drop at which the aspirated bulge formed a hemisphere (**Figure 3A-B**). We calculated cortical tension using the Laplace law, which accounts for cell and micropipette radii (see Materials and Methods), providing an integrated single-cell mechanical readout. We find that lipid loading approximately doubles cortical tension, from 0.18 mN/m in control cells to 0.35 mN/m (**Figure 3C**). Thus, the increase in cortical actin associated with lipid loading is accompanied by a substantial change in mitotic cell mechanics. Furthermore, the measured tension is also an effective stiffness, and past work predicts even a small increase in cortical actin as measured (**Figure 1G**) should cause a comparatively large increase in cortical stiffness (**Figure 3D**) (49).

**Figure 3.**
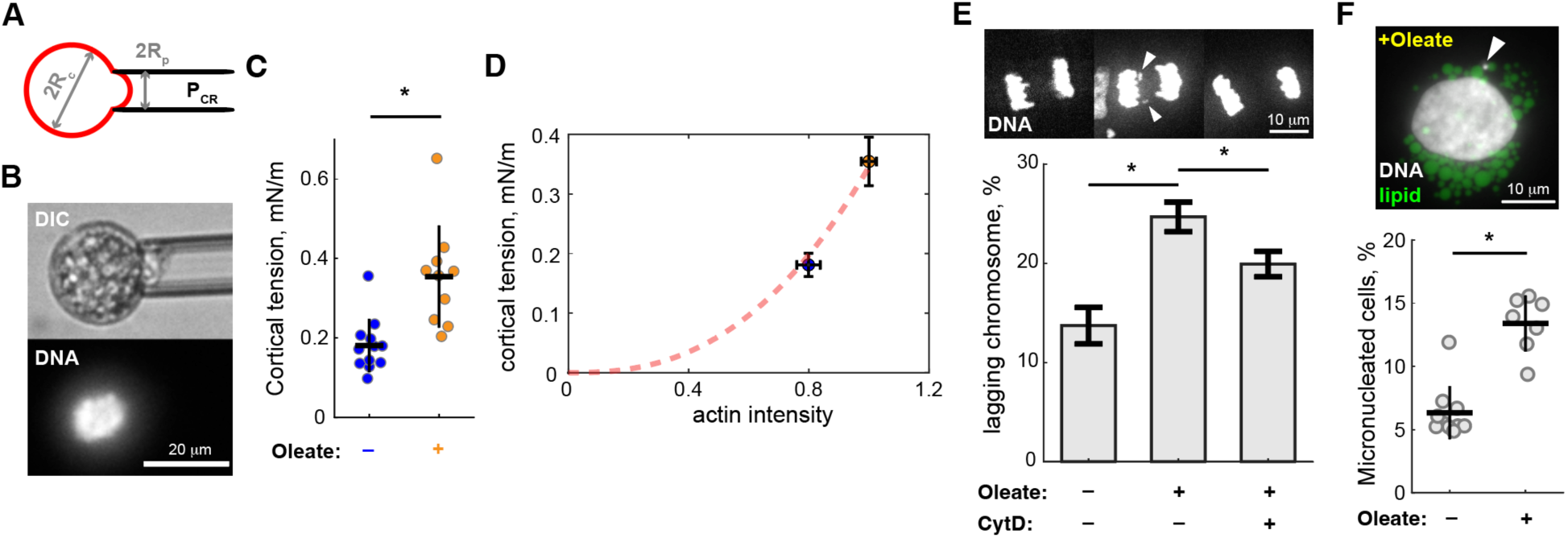
Lipid loading increases mitotic cortical tension and chromosome segregation errors associated with excess microtubule assembly. **(A)** Schematic shows key parameters for cortical tension measurements by micropipette aspiration: cell diameter (2R_c_), micropipette diameter (2R_p_), and the critical pressure drop (P_CR_) that generates a hemispheric bulge (see Materials and Methods). (**B**) Representative brightfield and DNA fluorescence images used to measure parameters for analyses and define mitotic cells, respectively. (**C**) Cortical tension measurements for cells with or without lipid loading (n=12 cells –oleate or 10 cells +oleate, pooled from three independent experiments). *P<0.05: two-tailed Student’s t-test. Lines: mean±SD. (**D**) Plot of cortical tension versus cortical actin from Figure 1G, with fitted curve (red dashes) used to compare to prior studies of actin mechanics (e.g. stiffness ∼ [actin]^2.5^)(49). Lines: mean±SEM. (**E**) Representative images and proportion of anaphase cells containing lagging chromosomes (arrowheads) for control cells, lipid-loaded cells, and lipid-loaded cells treated with cytochalasin D (n=350, 839, 979 cells from left to right, pooled from ≥ 3 independent experiments). Cells are stained with DAPI to label DNA. Error bars represent binomial standard errors, with significance (*P<0.05) determined by the χ2 test. (**F**) Representative image of a micronucleated cell and proportion of interphase cells containing micronuclei: DNA puncta (arrowhead) separated from the primary nucleus, with or without lipid loading (n∼2K cells for each condition per biological replicate; each dot represents one biological replicate). Cells are stained with DAPI and BODIPY to label DNA and lipid droplets, respectively. *P<0.05: two-tailed Student’s t-test. Lines: mean±SD.

### Lipid loading increases chromosome segregation errors associated with excess microtubule assembly

Mitotic fidelity depends on dynamic kinetochore-microtubule attachments, and excessive microtubule occupancy or stability can lead to incorrect attachments and chromosome segregation errors such as lagging chromosomes in anaphase (50). We therefore tested whether increased microtubule assembly following lipid loading promotes lagging chromosomes, defined as isolated chromosomes between the two segregating chromosome masses (51). Lagging chromosomes increased from 14% in control anaphase cells to 25% after lipid loading (**Figure 3E**). To test whether this increase is due to the decrease in accessible cytoplasmic volume following lipid loading, we partially restored cytoplasmic volume by actin depolymerization, which restores microtubule abundance in lipid-loaded cells (**Figure 2C**). We find that actin depolymerization with cytochalasin D partially rescues the lagging-chromosome phenotype.

We also quantified chromosome bridges, defined as chromatin connections between the two segregating chromosome masses (51). Bridges frequently arise from chromosome structural lesions or unresolved DNA linkages rather than the kinetochore-microtubule attachment errors that generate lagging chromosomes (1, 52). Bridge frequencies were comparable across control cells, lipid-loaded cells, and lipid-loaded cells treated with cytochalasin D (**Figure S2A**), arguing that effects of lipid loading are specific to microtubule assembly rather than a more general mitotic defect.

Because lagging chromosomes excluded from daughter nuclei can form micronuclei at mitotic exit, we next asked whether lipid loading increases micronucleus formation (1). Approximately 6% of control interphase Huh7 cells contained micronuclei, identified as DNA puncta adjacent to the primary nucleus (**Figure 3F**), similar to previous observations (53). Lipid loading increased this frequency to 13%, indicating that the observed lagging chromosomes in anaphase contribute to genome instability as micronuclei in the subsequent interphase.

Independent of volume-exclusion effects, lipid droplets can also act as mechanical stressors and deform interphase nuclei (30, 54). We therefore tested whether lipid droplets directly obstruct mitotic spindle assembly, similar to established effects of extracellular confinement, which restricts the space available for spindle assembly, leading to multipolar spindles and chromosome misalignment (22, 23, 55). We do not find such effects in lipid-loaded cells (**Figure S2B-C**), arguing against gross mechanical disruption of spindle assembly. Overall, these findings support a model in which volume exclusion and concentration-dependent changes in microtubule assembly contribute to impaired chromosome segregation.

### Lipid loading promotes chromosome loss in cancer cells

To determine whether lipid-associated chromosome instability extends beyond hepatocyte-derived cells, we examined U2OS osteosarcoma cells using a chromosome reporter (ChReporter) that detects loss of a tagged chromosome copy (**Figure 4A**) (23, 56). One allele of the constitutively expressed *LMNB1* gene on chromosome 5 is tagged with GFP, so that loss of the tagged chromosome 5 copy generates a GFP-negative daughter cell. Sequencing of GFP-positive and GFP-negative cells confirm the chromosome loss. Previous studies used this reporter to therefore quantify small changes in chromosome loss following mechanical confinement (23, 56), and inhibition of the spindle checkpoint kinase MPS1 also increases ChReporter-loss events (**Figure S3A**), validating reporter sensitivity to chromosome segregation errors.

**Figure 4.**
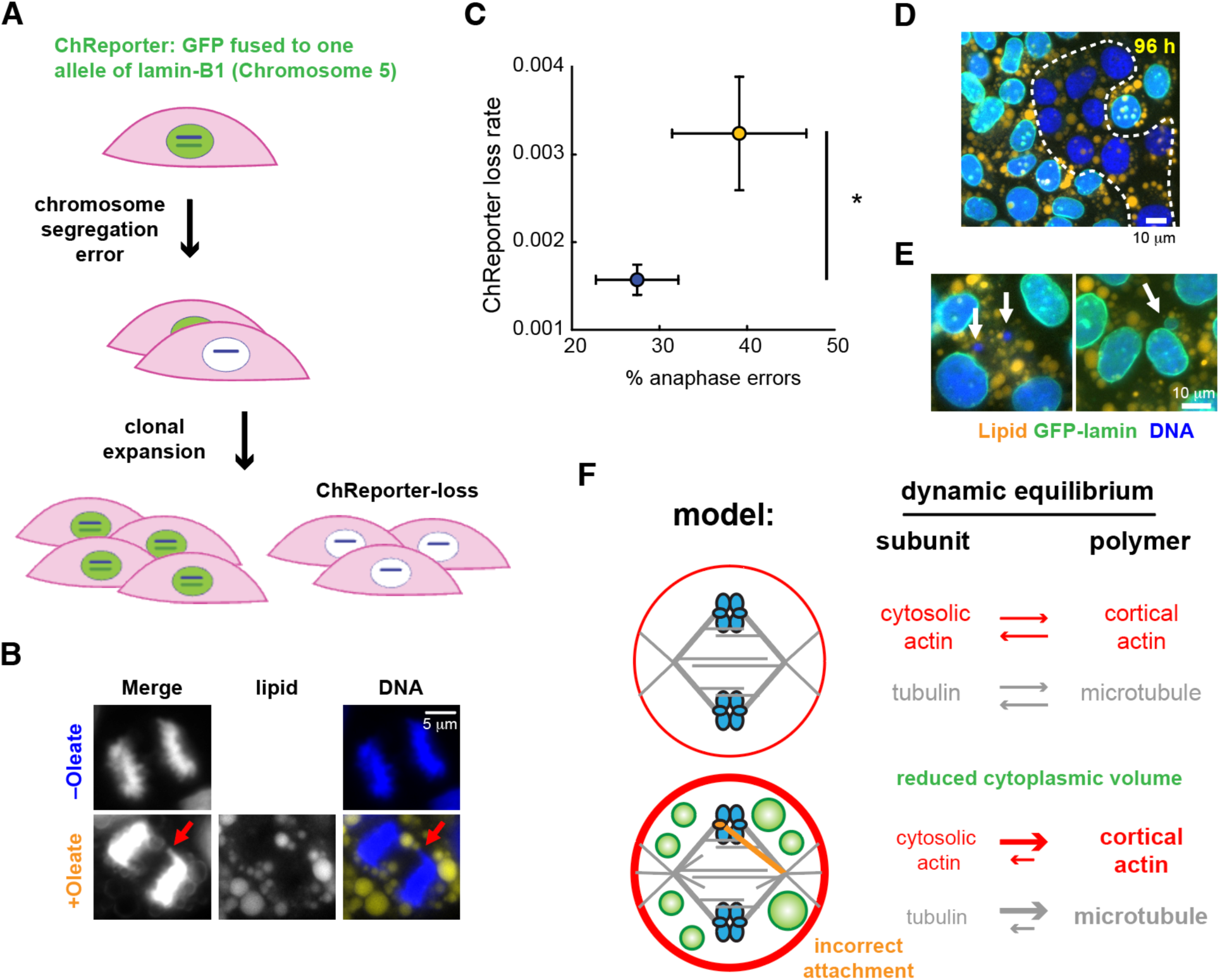
Lipid loading promotes chromosome loss in non-liver U2OS cells. **(A)** Chromosome reporter (ChReporter) assay: schematic shows chromosome loss monitored through monoallelic GFP tagging of a constitutively expressed gene (LMNB1) on chromosome 5 (23). Loss of the tagged chromosome 5 copy results in loss of GFP-Lamin B1 fluorescence, allowing detection and tracking of ChReporter-loss cells and their subsequent clonal expansion. **(B-C)** Relationship between anaphase chromosome segregation errors and ChReporter-loss rate. (B) Representative images of chromosome segregation in control and lipid-loaded cells. DNA and lipid droplets were labeled with Hoechst and BODIPY, respectively. Red arrows mark lagging chromosomes. (C) Increasing anaphase errors are associated with increased ChReporter loss rate, quantified after 72-96 h of lipid loading (n>3K cells for both – oleate and +oleate). Error bars: SEM. ChReporter-loss: *P<0.05, Welch t-test. **(D-E)** Chromosome instability events detected by the ChReporter assay. Images show DNA, lipid droplets, and nuclear envelopes visualized with Hoechst, BODIPY, and GFP-Lamin B1, respectively. Loss of nuclear GFP-Lamin B1 fluorescence denotes loss of the tagged chromosome. (D) Colony formation after 96 h. The formation of ChReporter-loss colonies (outlined by white dashed lines) indicates that the chromosome-loss state was compatible with continued proliferation and stably propagated through subsequent divisions. (E) Micronuclei (arrows) showed variable GFP-Lamin B1 signal, reflecting distinct nuclear-envelope states. **(F)** Dynamic equilibrium model. Without lipid loading, cytoskeletal subunits and polymers remain in a balance compatible with mitotic progression. The model proposes that lipid droplet accumulation reduces accessible cytoplasmic volume, increases effective subunit concentration, and shifts the balance toward polymer assembly. Increased cortical assembly is associated with higher cortical tension. Increased microtubule assembly is associated with incorrect kinetochore-microtubule attachments leading to chromosome segregation errors.

Lipid loading progressively increases droplet abundance in U2OS cells (**Figure S3B**), slows cell proliferation (**Figure S3C**), and increases cell death after prolonged lipid accumulation (**Figure S3D**), consistent with prior studies linking sustained oleate exposure to cellular stress and reduced proliferative capacity (57). We again find that lipid loading increases anaphase errors, and we show ChReporter-loss events increase by 2-fold (**Figure 4B-C**), consistent with ChReporter-loss events arising from chromosome segregation errors. Furthermore, both ChReporter-containing and ChReporter-loss cells continue to proliferate at a comparable rate (**Figure S3C,E**), forming colonies over 96 h (**Figure 4D**), consistent with the ability of cancer cells to tolerate chromosomal abnormalities during proliferation. We also observed micronuclei in lipid-loaded cells, indicating chromosomal instability (**Figure 4E**), and some micronuclei retained detectable GFP-Lamin B1 signal, whereas others lacked it, suggesting heterogeneity in micronuclear envelope integrity and susceptibility to rupture and DNA damage (58). Together, these findings show that lipid loading increases chromosome loss in a non-liver cancer cell line and extends the chromosome instability phenotype beyond hepatoma cells.

## Discussion

Our results identify cytoplasmic volume as a physical regulator of mitotic organization. Lipid droplet accumulation reduces the cytoplasmic space accessible to soluble proteins without substantially expanding mitotic cell volume, thereby increasing total cytoplasmic protein concentration (**Figure 1A-D, S1A**). Free actin and tubulin concentrations also increase, accompanied by increased cortical actin, spindle microtubules, and microtubule regrowth (**Figure 1E-H, S1B**). Volume expansion, using either hypotonic medium or actin depolymerization, reduces cytoskeletal polymers, supporting a concentration-dependent mechanism (**Figure 2**). At the functional level, lipid loading increases cortical tension and chromosome segregation errors (**Figure 3**) in Huh7 cells and chromosome loss in U2OS cells (**Figure 4A-E**). We therefore propose a dynamic-equilibrium model in which lipid droplet accumulation shifts cytoskeletal proteins toward polymerized states, altering both cortical mechanics and chromosome segregation (**Figure 4F**).

The increase in cortical tension suggests one potential consequence of lipid accumulation for cells dividing under mechanical resistance created by the tissue environment. During early mitosis, actomyosin contractility and hydrostatic pressure drive cell rounding, creating space for spindle assembly (18, 20-22, 48). During later stages, actomyosin-generated forces also contribute to cell elongation and cytokinesis in three-dimensional environments (59). Our findings suggest that intracellular lipid accumulation enhances the force-generating capacity of the mitotic cortex through increased cortical tension. This process may help tumor cells divide within stiff environments, similar to the epithelial-to-mesenchymal (EMT) transition, which can increase mitotic rounding strength through altered cortical mechanics (60). This framework links intracellular lipid accumulation to a physical adaptation required for continued proliferation in mechanically restrictive tissues. It is notable, however, that such adaptations, including EMT in tumor evolution, can also promote chromosomal instability and heritable genetic changes (61).

The increase in spindle microtubule assembly suggests another potential consequence of lipid accumulation: reduced chromosome segregation fidelity. Intracellular reorganization can act through steric obstruction, as endomembrane expansion or mislocalization can disrupt chromosome dynamics (27, 62-65). However, our findings that lipid loading did not increase chromosome misalignment or multipolar spindle formation (**Figure S2B-C**) argue against gross steric disruption of spindle assembly. Instead, excessive or overly stable kinetochore-microtubule attachments can favor merotelic attachment errors, in which one kinetochore attaches to both spindle poles. These errors evade the spindle assembly checkpoint and persist into anaphase as lagging chromosomes (50, 66). We show that lipid-loading increases spindle microtubule abundance and lagging chromosomes, and that both of these outcomes are partially suppressed by volume expansion (**Figures 2C, 3E**). These findings suggest that intracellular lipid accumulation promotes attachment errors and chromosome instability by altering spindle dynamics.

Micronuclei can amplify the consequences of chromosome segregation errors. They frequently undergo abnormal nuclear-envelope assembly or collapse (58), making their chromosomes susceptible to defective DNA replication, DNA damage, and complex rearrangements (1, 2, 52). Nuclear-envelope rupture can also expose micronuclear DNA to cGAS-STING signaling (9, 10). Thus, the lipid-induced lagging chromosomes and micronuclei can contribute to lipotoxic stress through DNA damage and inflammatory signaling. The ChReporter experiments further demonstrate that lipid loading generates chromosome loss events and that the resulting daughter cells can remain proliferative. Together, these findings identify a route from lipid-induced mitotic defects to longer-term genome instability in proliferating cancer cells.

Our findings are broadly relevant to cancer proliferation, including some sarcomas that accumulate lipid droplets (liposarcomas), but they are especially relevant to steatotic liver disease, in which lipid droplets can occupy a substantial fraction of hepatocyte volume and deform intracellular structures (30, 33). Adult hepatocytes retain proliferative capacity during homeostasis and regeneration (34-36), allowing lipid-rich cells to enter mitosis. Our data suggest that lipid-driven increases in cytoplasmic concentration alter mitotic cytoskeletal mechanics. As steatotic liver disease progresses toward fibrosis and hepatocellular carcinoma, intracellular lipid accumulation coincide with increasingly remodeled and mechanically restrictive tissue environments (11-14, 67). In cancer cells, these lipid-induced cytoskeletal changes could provide two complementary advantages. Increased actin assembly and cortical tension can support division under mechanical resistance, while increased microtubule assembly promotes chromosome instability. Together, these effects couple the mechanical adaptation required for continued proliferation to the genomic diversification that supports tumor evolution. Testing this coupling directly in primary hepatocytes, organoids, and mechanically defined three-dimensional models will be important for determining its contribution to liver disease progression.

More generally, lipid droplets are ubiquitous organelles and accumulate in many metabolic and malignant contexts (29). Our U2OS studies support the idea that volume exclusion represents a general physical mechanism linking lipid accumulation to chromosomal and genomic instability across cellular contexts. More generally, our findings identify accessible cytoplasmic volume as an underappreciated variable that can couple intracellular lipid accumulation to macromolecular assembly, cell mechanics, and genome inheritance without requiring direct mutations in genes encoding components of the mitotic machinery.

## Materials and Methods

### Small-molecule inhibitors

Stocks were prepared in DMSO (ATCC) and stored at -20 °C. Stock concentrations were 20 mM S-Trityl-L-Cysteine (STLC, Eg5 inhibitor; Sigma Aldrich), 1 mg/mL nocodazole (Sigma Aldrich), 1 mM cytochalasin D (APExBIO), and 5 mM proTAME (MedChemExpress). Fresh aliquots were used for all experiments. For the Chromosome Reporter assays, MPS1 inhibitor Reversine (Cayman Chemicals) was used for 16 h followed by drug washout and 4 days rest.

### Cell culture, fixation, and staining

The liver cell line Huh7 was passaged in growth medium containing Dulbecco’s Modified Eagle’s Medium (DMEM; Corning) plus 10% Fetal Bovine Serum (HyClone) and 1% penicillin-streptomycin (Life technologies), with 5% CO_2_ and a humidified atmosphere at 37 °C. To prepare oleate-BSA stock, 20 mM sodium oleate (Sigma Aldrich) was dissolved in 10 mM NaOH and incubated at 70 °C with shaking at 300 rpm for 30 min. Appropriate proportions of the oleate solution and 10 mM NaOH, totaling one volume, were then mixed with four volumes of 5% (w/v) fatty acid-free BSA (Sigma-Aldrich) and incubated at 37 °C with shaking at 300 rpm for an additional 30 min. These produced stocks containing 0, 2, 3, or 4 mM oleate and 4% BSA. For lipid loading, cells were cultured for 2 days on 22 × 22 mm coverslips (Bellco) coated with 0.1 mg/mL rat tail type I collagen (Corning) in DMEM containing 1% penicillin-streptomycin and the appropriate oleate-BSA stock at a 1:4 (v/v) stock-to-medium ratio, yielding final oleate concentrations of 0, 0.4, 0.6, or 0.8 mM and a final BSA concentration of 0.8%. Cells were then subjected to the indicated short-term treatments: small-molecule inhibitors for 2-3 h to induce mitotic arrest or for 1 h to depolymerize the cytoskeleton, cold shock at 4 °C for 15 min to depolymerize microtubules or for 60 min followed by rewarming at 37 °C for 3 min to examine microtubule regrowth, or osmotic shock for 30 min before fixed-cell analysis of cortical actin or for 10-20 min during live-cell imaging of microtubules.

Cells were fixed by 4% formaldehyde (Thermo Scientific) prepared in PHEM buffer (60 mM PIPES, 25 mM HEPES, 10 mM EGTA, and 4mM Mg_2_SO_4_, pH 6.9) for cytoskeletal immunostaining or in PBS for all other assays. For measurements of free cytoskeletal proteins, cells were fixed before permeabilization with 1% (v/v) Triton X-100 (Sigma-Aldrich). For measurements of cytoskeletal polymers, cells were permeabilized during fixation to extract soluble proteins.

After fixation, cells were incubated with primary antibodies or staining reagents at 4 °C overnight. To stain for protein amine groups, samples were crosslinked with 200 ng/mL Succinimidyl ester (NHS-ester; Invitrogen A37573). For unlabeled primary antibodies, cells were then stained with secondary antibodies before mounting with DAPI-included medium (Vector Labs). To reduce non-specific antibody binding, cells were blocked by 2% BSA (Fisher BioReagent) in PHEM before loading primary antibodies and washed 3x5 min with 0.1 vol% Triton X-100 in PHME or PBS after loading antibodies or reagents. The following primary antibodies and fluorescent probe were used: anti-α-tubulin (DM1α; Sigma Aldrich) at 1:100 to stain regrown microtubules, Alexa Fluor 488-conjugated anti-β-tubulin (9F3; Cell signaling) at 1:100 for microtubules and 1:200 dilution for free tubulin, anti-β-actin (AC-74; Sigma Aldrich) at 1:100-1:150 for cortical actin and 1:100-1:500 for free actin, Alexa Fluor 568-conjugated phalloidin (Invitrogen) at 1:200 to stain actin filament, anti-γ-tubulin (GTU-88; Sigma Aldrich) at 1:500 to stain spindle poles, and anti-CENPB (H-65; Santa Cruz) at 1:500 to stain centromeres. The following secondary antibodies (Invitrogen) were used: Alexa Fluor 555-conjugated anti-mouse antibody at 1:150 for actin filaments and 1:1,000 dilution for free actin, Alexa Fluor 647-conjugated anti-mouse antibody at 1:100 for regrown microtubules and 1:500 for spindle poles, and Alexa Fluor 555-conjugated anti-rabbit antibody at 1:500 for staining centromeres. To visualize lipid droplets, cells were stained with the BODIPY 493/503 (Thermo Fisher;1:1,000-1:3,000) during secondary antibody incubation and then washed with PBS without Triton X-100. To measure microtubule intensity upon osmotic expansion, cells were labeled with SPY-tubulin at 1:1,000 dilution and Hoechst 33342 at 1:2,000 dilution for 2-4 h to stain for microtubules and DNA, respectively.

For U2OS cells, Tris HCL-Hydroxymethyl Aminomethane Hydrochloride-and Tris Base (both from Thermo Fisher Scientific) were dissolved in deionized water and combined with Fatty Acid-Free BSA (Sigma-Aldrich). The resulting solution was supplemented with oleic acid (Sigma-Aldrich), well-mixed, and purified using a 0.20-μm syringe filter (Thermo Fisher Scientific). The resulting stock solution was mixed with complete DMEM media to obtain a final oleate concentration of 1 mM. BODIPY dye (Invitrogen, D3835) was added at a 1:1,000 dilution to the media-oleic acid mix prior to media replacement into pre-seeded well plates. Cells were incubated in the mixture for a duration of 24-96 h. Cell nuclei were stained using Hoechst 33342 (H3570; Thermo Fisher Scientific) for 15 min and washed 2x with PBS before imaging.

### Micropipette aspiration

Cells were treated with 40 μM STLC to enrich mitotic cells, and then resuspend onto a Matrigel bed (Corning Matrigel 354234) supplemented with L15, 40 μM STLC, and 2000x-diluted Hoechst 33342 for 1 hour before aspiration. A glass capillary (1 mm outer diameter/0.75 mm inner diameter, World Precision Instruments TW100-3) was pulled on a Browning/Flaming type pipette puller (Sutter Instruments P-97) and cut to inner diameters of ∼5-8 μm and bent with a De Fonbrune microforge. The micropipette was then backfilled with 3% (w/v) BSA in PBS to prevent cell adhesion and placed in needle holder (Narishige) connected via PTFE tubing to a custom-built dual-stage water manometer. The micropipette was positioned near a cell by a micromanipulator (Narishige) attached to a TE300 microscope (Nikon). Images were acquired with a 40x/0.6 NA ELWD objective on an Evolve Delta EMCCD camera (Photometrics) using μManager v2 software (68). Aspiration was applied manually by adjusting the height of the water reservoir attached to the micropipette in increments of approximately -1 mm (0.1 cm H_2_O = 9.8 Pa) measured with a micrometer. Cortical tension γ was measured as in (69) using the Law of Laplace:

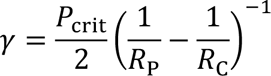

where *P*_crit_ is the critical pressure at which a hemispherical protrusion of the cell forms in the micropipette, *R*_P_ is the radius of the micropipette, and *R*_C_ is the radius of the cell.

### ChReporter assay

Monoallelic GFP-Lamin B1 tagging was performed as previously described (23). Briefly, gene editing was used to fuse mEGFP to the endogenous *LMNB1* gene on a single allele. The AICSDP10:LMNB1-mEGFP donor construct (Addgene plasmid #87422; RRID: Addgene_87422) was used to generate the LMNB1-mEGFP ChReporter, enabling visualization of Lamin B1 by fluorescence microscopy and flow cytometry.

At each time point, ChReporter-loss events were identified as GFP-negative colonies or isolated GFP-negative cells. Each colony was counted as a single loss event, regardless of colony size, because its constituent cells were assumed to be clonal descendants of one ancestral loss event. Each isolated GFP-negative cell was likewise counted as a single event and presumed to represent a more recent loss. The ChReporter-loss rate was calculated by dividing the sum of GFP-negative colonies and isolated cells by the estimated cumulative number of cell divisions, defined as the total cell number at the corresponding time point minus the number of cells initially plated. This value estimates the frequency of ChReporter-loss events per cell division. The calculation assumes negligible cell death, that each net increase of one cell represents one completed division, and that loss of nuclear GFP-lamin B1 signal reflects loss of the tagged chromosome, as validated previously (23).

### Image acquisition, processing, and statistical tests

For Huh7 cells, fixed cells or live cells at 37 °C were imaged with a confocal microscope (DM4000; Leica), equipped with a 63× glycerin immersion objective or a 100× 1.4 NA oil immersion objective (Leica), an XY Piezo-Z stage (Applied Scientific Instrumentation), a CSU10 spinning disk (Yokogawa), an electron multiplier charge-coupled device camera (ImageEM; Hamamatsu Photonics), and a 4-line laser module (405 nm, 488 nm, 561 nm, and 639 nm; Vortran Stradus VersaLase 4), as previously described (70). Images were first processed (max-projection, mean-projection, or single-slice selection), and then intensities were measured by the Fiji::Measure Macro. Cell volume was calculated by summing the areas enclosed by the cortical actin signal across a 20-μm z-stack acquired at 1-μm intervals. Lipid volume was calculated similarly by summing the BODIPY-positive areas across all z-slices. Cytoplasmic volume was calculated for each cell by subtracting lipid volume from total cell volume. To estimate the concentrations of soluble proteins, free actin, or free tubulin, fluorescence intensity was measured at ten randomly selected cytoplasmic locations in a single focal plane positioned near the cell midplane and averaged for each cell. Cortical actin intensity was quantified as the mean fluorescence intensity along the cell cortex in a midplane optical section. Spindle microtubule intensity was quantified as the mean fluorescence signal within a pole-centered circular region on a mean-intensity projection, using diameters of 13 μm for steady-state microtubules and 6.5 μm for regrown microtubules. All reported fluorescence intensities were corrected by subtracting the local background measured outside the boundary of each analyzed cell and normalized within each experimental day to the indicated reference group (−oleate or +oleate), as specified in the figure legends. Data from measurements were further analyzed by MATLAB.

To image U2OS cells, lower magnification epifluorescence and brightfield images were obtained from an Olympus IX71 microscope with 20x /0.4-NA or 40×/0.6-NA objective and a digital EMCCD camera (Cascade 512B; Photometrics). Widefield images were acquired with Zeiss Axio Observer 7 inverted microscope with 20x/0.8-NA objective, equipped with dual cameras: Zeiss Axiocam 702 monochrome CMOS camera and Zeiss Axiocam 503 color CCD camera. Experiments were performed on fixed wet samples immersed in PBS in 6 well glass bottom plates (Cellvis).

Continuous measurements were compared between groups using two-tailed Student’s t tests. Proportions were compared using the χ2 tests.

## Acknowledgments

The authors thank the Philly Chromo Club, Physical Sciences Oncology Center, and Penn Center for Genome Integrity for thoughtful discussions. We also thank the Penn-SOM Cell & Developmental Biology Microscopy Core and Dr. Rebecca Wells for sharing reagents and protocols for hepatoma cell culture and lipid accumulation.

## Competing interests

The authors claim no competing financial interests.

## Funding

This work was supported by the Penn Center for Genome Integrity and grants from the National Institutes of Health: GM122475 to M.A.L. U54-CA193417, Abramson Cancer Center Support Grant P30 CA016520, the Center for Molecular Studies in Digestive and Liver Diseases grant P30-DK050306, and P01 CA265794.

## Data and resource availability

The datasets generated and analyzed during the current study are available from the corresponding author on reasonable request.

## Author contributions

GYC designed and conducted cell biology experiments and wrote the manuscript. LJD conducted micropipette aspiration assay and data analyses and wrote the assay methods. JSG and ILI conducted the ChReporter assay and data analyses, and ILI wrote the assay methods. DED designed and supervised experiments for micropipette aspiration and the ChReporter assays. MAL designed experiments and edited the manuscript.

## Materials and Correspondence

Cell lines and protocols are available upon requests. The corresponding authors adhere to the NIH Grants Policy and Sharing of Unique Research Resources. Correspondence and requests for materials should be addressed to MAL.

**Supplementary Information** is available for this paper.

---

**Figure S1. Related to Figure 1.**
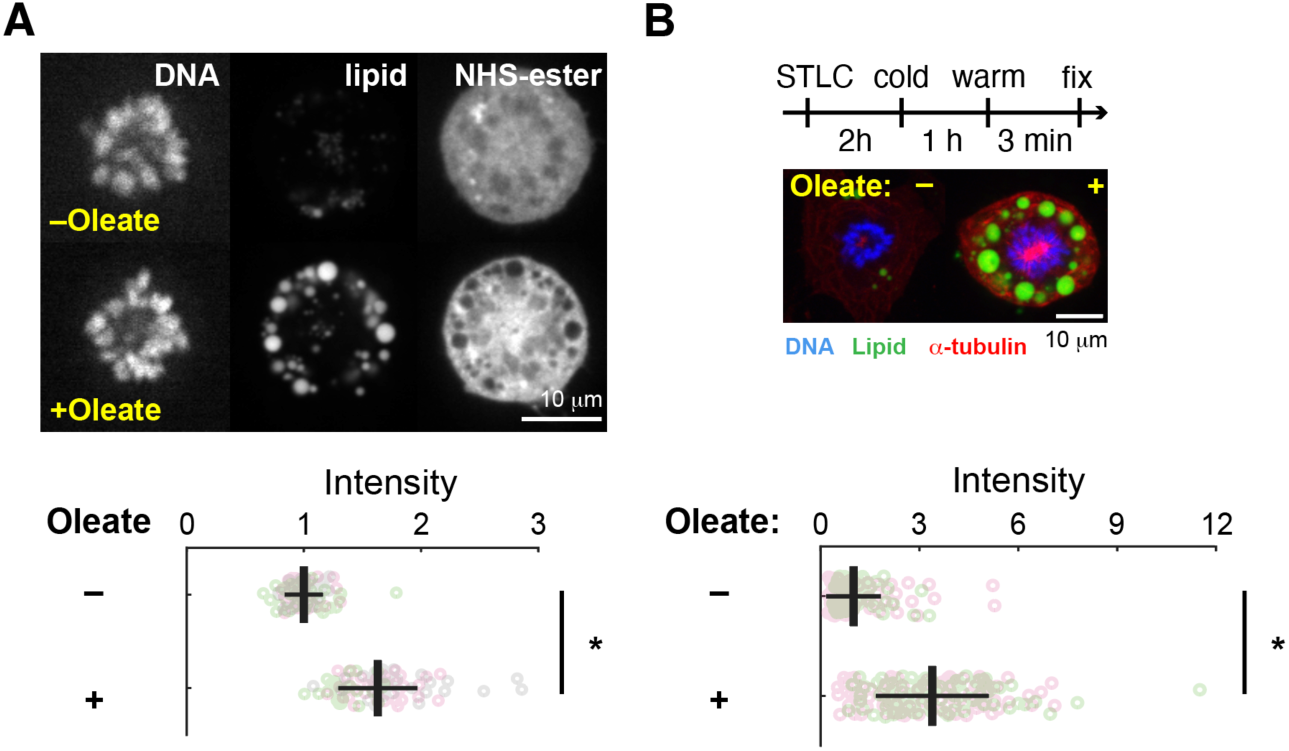
Lipid loading increases total protein concentration and microtubule regrowth in mitotic cells. **(A)** Huh7 cells were treated with or without 800 μM oleate, arrested in mitosis by kinesin-5 inhibition, and labeled with NHS-ester to label amine groups as a proxy for total protein concentration. Representative images show DAPI, BODIPY, and NHS-ester signals in optical sections of mitotic cells. Graph shows NHS-ester intensity in each cell. Each dot represents a single cell (n=96 cells – oleate or 92 cells +oleate, pooled from three independent experiments indicated by colors). **(B)** Lipid-loaded Huh7 cells were treated with STLC, with cold for 1 h to depolymerize microtubules, then rewarmed to regrow asters for 3 min before fixation. Representative images show DAPI, BODIPY, and α-tubulin to label DNA, lipid droplets, and microtubule polymers, respectively. Each dot represents a single cell (n=162 cells – oleate or 170 cells +oleate, pooled from two independent experiments indicated by colors). Intensities are plotted in arbitrary units, with the –oleate condition at 1.0 within each replicate. *P<0.05: two-tailed Student’s t-test. Lines: mean±SD.

**Figure S2. Related to Figure 3.**
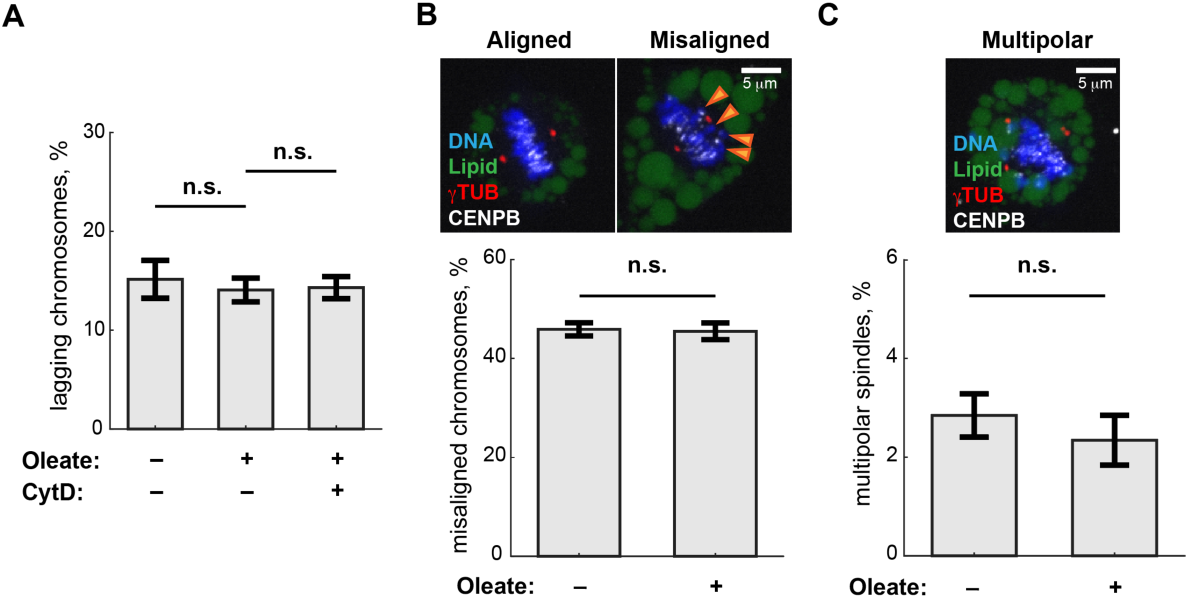
Increased microtubule polymers by lipid loading does not increase chromosome bridges, misaligned chromosomes, or multipolar spindles. **(A)** Proportion of anaphase cells containing chromosome bridges for control cells, lipid-loaded cells, and lipid-loaded cells treated with 1μM cytochalasin D (n=350, 839, 979 cells from left to right, pooled from ≥ 3 independent experiments). Error bars represent binomial standard errors, with significance (*P<0.05) determined by the χ2 test. (**B-C**) Representative images and error frequency for chromosome misalignment (B) and multipolar spindle formation (C). Cells are treated with or without 600 μM oleate, and then stained with DAPI, BODIPY, γ-tubulin, and CENP-B to label DNA, lipid droplets, spindle poles, and centromeres, respectively (n=1399 cells for –oleate and 875 cells for +oleate in B, pooled from three independent experiments; n=1440 cells for – oleate and 896 cells for +oleate in C, pooled from three independent experiments). Arrowheads represent misaligned chromosomes separated from the metaphase plate. Error bars in panels A-C represent binomial standard errors, with significance (*P<0.05) determined by the χ2 test.

**Figure S3. Related to Figure 4.**
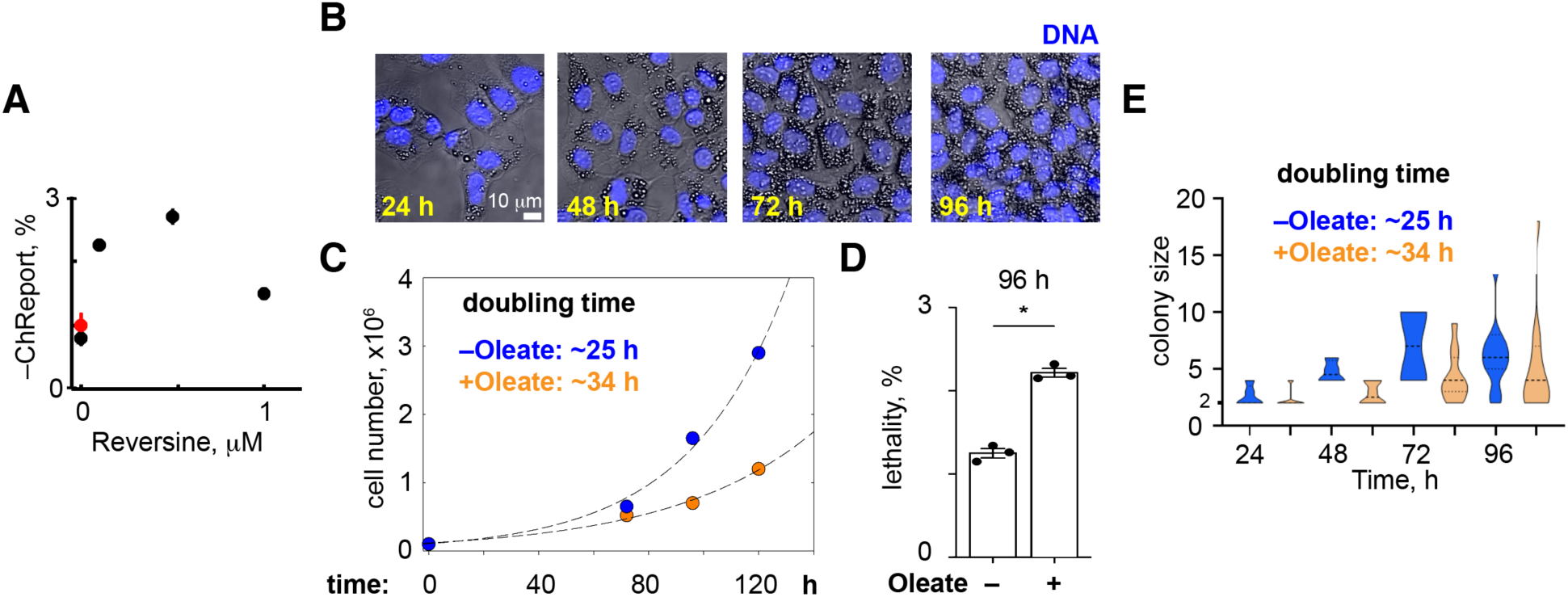
Lipid loading promotes chromosome loss in non-liver U2OS cells. **(A)** Fraction of cells lacking GFP-Lamin B1, quantified by flow cytometry (black; 60K+ cells per data point) or fluorescence imaging (red; ∼30K cells per data point). As a positive control, cells were treated with increasing concentrations of Reversine, an MPS1 inhibitor that disrupts the spindle assembly checkpoint, for 16 h to induce chromosome segregation errors, followed by a 4-day recovery period. Error bars: SEM. **(B-D)** Effects of lipid loading on cell proliferation and survival. (B) Representative phase-contrast and DNA fluorescence images showing progressive accumulation of lipid droplets in cells treated with 1 mM oleate. (C) Cell numbers over time in the absence (blue) or presence (orange) of lipid loading. Doubling times were calculated from exponential growth fits (dashed lines). (D) Cell lethality after 4 days of lipid loading (n>30K cells for both –oleate and +oleate; N=3 replicates). Error bars: SEM. *P<0.05. **(E)** Proliferation of ChReporter-loss cells. Colony sizes of ChReporter-loss cells were quantified over time in control and lipid-loaded conditions. A colony contains at least two daughter cells. Doubling times were calculated as in C, with N_0_=1. Violin plots visualize the distribution of colony sizes at each time point. The width of each violin represents the density of observations, with the median and interquartile range indicated within each violin. The appearance of small colonies at later time points is consistent with late ChReporter-loss events.

## Notes

### Competing Interest Statement

The authors have declared no competing interest.

## References

1. A. Mazzagatti, J. L. Engel, P. Ly, Boveri and beyond: Chromothripsis and genomic instability from mitotic errors. Mol Cell 84, 55–69 (2024).

2. M. L. Leibowitz, C. Z. Zhang, D. Pellman, Chromothripsis: A New Mechanism for Rapid Karyotype Evolution. Annu Rev Genet 49, 183–211 (2015).

3. M. S. Levine, A. J. Holland, The impact of mitotic errors on cell proliferation and tumorigenesis. Genes Dev 32, 620–638 (2018).

4. L. M. Merlo, J. W. Pepper, B. J. Reid, C. C. Maley, Cancer as an evolutionary and ecological process. Nat Rev Cancer 6, 924–935 (2006).

5. T. J. Mitchison, J. Pineda, J. Shi, S. Florian, Is inflammatory micronucleation the key to a successful anti-mitotic cancer drug? Open Biol 7, 170182 (2017).

6. K. A. Knouse, T. Davoli, S. J. Elledge, A. Amon, Aneuploidy in Cancer: Seq-ing Answers to Old Questions. Annual Review of Cancer Biology 1, 335–354 (2017).

7. B. Orr, D. A. Compton, A double-edged sword: how oncogenes and tumor suppressor genes can contribute to chromosomal instability. Front Oncol 3, 164 (2013).

8. H. J. Tsai et al., Hypo-osmotic-like stress underlies general cellular defects of aneuploidy. Nature 570, 117–121 (2019).

9. M. Motwani, S. Pesiridis, K. A. Fitzgerald, DNA sensing by the cGAS-STING pathway in health and disease. Nat Rev Genet 20, 657–674 (2019).

10. A. Ablasser, Z. J. Chen, cGAS in action: Expanding roles in immunity and inflammation. Science 363, eaat8657 (2019).

11. R. K. Jain, J. D. Martin, T. Stylianopoulos, The role of mechanical forces in tumor growth and therapy. Annu Rev Biomed Eng 16, 321–346 (2014).

12. H. T. Nia, L. L. Munn, R. K. Jain, Physical traits of cancer. Science 370, eaaz0868 (2020).

13. C. R. Pfeifer, C. M. Alvey, J. Irianto, D. E. Discher, Genome variation across cancers scales with tissue stiffness - An invasion-mutation mechanism and implications for immune cell infiltration. Curr Opin Syst Biol 2, 103–114 (2017).

14. D. Wirtz, K. Konstantopoulos, P. C. Searson, The physics of cancer: The role of physical interactions and mechanical forces in metastasis. Nat Rev Cancer 11, 512–522 (2011).

15. M. Raab et al., ESCRT III repairs nuclear envelope ruptures during cell migration to limit DNA damage and cell death. Science 352, 359–362 (2016).

16. C. M. Denais et al., Nuclear envelope rupture and repair during cancer cell migration. Science 352, 353–358 (2016).

17. J. Irianto et al., Nuclear constriction segregates mobile nuclear proteins away from chromatin. Mol Biol Cell 27, 4011–4020 (2016).

18. M. P. Stewart et al., Hydrostatic pressure and the actomyosin cortex drive mitotic cell rounding. Nature 469, 226–230 (2011).

19. E. Fischer-Friedrich, A. A. Hyman, F. Jülicher, D. J. Müller, J. Helenius, Quantification of surface tension and internal pressure generated by single mitotic cells. Sci Rep 4, 6213 (2014).

20. S. Son et al., Resonant microchannel volume and mass measurements show that suspended cells swell during mitosis. J Cell Biol 211, 757–763 (2015).

21. E. Zlotek-Zlotkiewicz, S. Monnier, G. Cappello, M. L. Berre, M. Piel, Optical volume and mass measurements show that mammalian cells swell during mitosis. J Cell Biol 211, 765–774 (2015).

22. O. M. Lancaster et al., Mitotic rounding alters cell geometry to ensure efficient bipolar spindle formation. Dev Cell 25, 270–283 (2013).

23. B. H. Hayes et al., Confinement plus myosin-II suppression maximizes heritable loss of chromosomes, as revealed by live-cell ChReporters. J Cell Sci 136, jcs260753 (2023).

24. W. T. Silkworth, I. K. Nardi, L. M. Scholl, D. Cimini, Multipolar spindle pole coalescence is a major source of kinetochore mis-attachment and chromosome mis-segregation in cancer cells. PLoS One 4, e6564 (2009).

25. N. J. Ganem, S. A. Godinho, D. Pellman, A mechanism linking extra centrosomes to chromosomal instability. Nature 460, 278–282 (2009).

26. S. M. A. Lens, R. H. Medema, Cytokinesis defects and cancer. Nat Rev Cancer 19, 32–45 (2019).

27. H. Merta et al., Cell cycle regulation of ER membrane biogenesis protects against chromosome missegregation. Dev Cell 56, 3364–3379.e3310 (2021).

28. A. Goupil et al., Chromosomes function as a barrier to mitotic spindle bipolarity in polyploid cells. J Cell Biol 219 (2020).

29. J. A. Olzmann, P. Carvalho, Dynamics and functions of lipid droplets. Nat Rev Mol Cell Biol 20, 137–155 (2019).

30. A. E. Loneker et al., Lipid droplets are intracellular mechanical stressors that impair hepatocyte function. Proc Natl Acad Sci U S A 120, e2216811120 (2023).

31. P. Lappalainen, T. Kotila, A. Jegou, G. Romet-Lemonne, Biochemical and mechanical regulation of actin dynamics. Nat Rev Mol Cell Biol 23, 836–852 (2022).

32. R. Ohi, C. Strothman, M. Zanic, Impact of the ’tubulin economy’ on the formation and function of the microtubule cytoskeleton. Curr Opin Cell Biol 68, 81–89 (2021).

33. L. K. Chin, N. D. Theise, A. E. Loneker, P. A. Janmey, R. G. Wells, Lipid droplets disrupt mechanosensing in human hepatocytes. Am J Physiol Gastrointest Liver Physiol 319, G11–G22 (2020).

34. K. Yanger et al., Adult hepatocytes are generated by self-duplication rather than stem cell differentiation. Cell Stem Cell 15, 340–349 (2014).

35. T. Mitaka, N. Ichinohe, N. Tanimizu, "Small Hepatocytes" in the Liver. Cells 12 (2023).

36. F. Chen et al., Broad Distribution of Hepatocyte Proliferation in Liver Homeostasis and Regeneration. Cell Stem Cell 26, 27–33.e24 (2020).

37. P. J. Gunn, C. J. Green, C. Pramfalk, L. Hodson, In vitro cellular models of human hepatic fatty acid metabolism: differences between Huh7 and HepG2 cell lines in human and fetal bovine culturing serum. Physiological Reports 5, e13532 (2017).

38. M. Ricchi et al., Differential effect of oleic and palmitic acid on lipid accumulation and apoptosis in cultured hepatocytes. J Gastroenterol Hepatol 24, 830–840 (2009).

39. L. Schwingshackl, G. Hoffmann, Monounsaturated fatty acids and risk of cardiovascular disease: synopsis of the evidence available from systematic reviews and meta-analyses. Nutrients 4, 1989–2007 (2012).

40. Y. Ni et al., Circulating Unsaturated Fatty Acids Delineate the Metabolic Status of Obese Individuals. eBioMedicine 2, 1513–1522 (2015).

41. R. A. Veitia, DNA Content, Cell Size, and Cell Senescence. Trends Biochem Sci 44, 645–647 (2019).

42. G. E. Neurohr, A. Amon, Relevance and regulation of cell density. Trends Cell Biol 30, 213–225 (2020).

43. Z. Lin et al., TTC5 mediates autoregulation of tubulin via mRNA degradation. Science 367, 100-104 (2020).

44. T. Mitchison, M. Kirschner, Microtubule assembly nucleated by isolated centrosomes. Nature 312, 232–237 (1984).

45. T. Mitchison, M. Kirschner, Dynamic instability of microtubule growth. Nature 312, 237–242 (1984).

46. N. Mchedlishvili, H. K. Matthews, A. Corrigan, B. Baum, Two-step interphase microtubule disassembly aids spindle morphogenesis. BMC Biol 16, 14 (2018).

47. Y. A. Panda, E. Fischer-Friedrich, Regulation of plasma membrane tension through hydrostatic pressure and actin protrusion forces. bioRxiv 10.1101/2025.03.24.645030 (2025).

48. A. V. Taubenberger, B. Baum, H. K. Matthews, The Mechanics of Mitotic Cell Rounding. Front Cell Dev Biol 8, 687 (2020).

49. D. A. D. Flormann et al., The structure and mechanics of the cell cortex depend on the location and adhesion state. Proc Natl Acad Sci U S A 121, e2320372121 (2024).

50. K. M. Godek, L. Kabeche, D. A. Compton, Regulation of kinetochore-microtubule attachments through homeostatic control during mitosis. Nat Rev Mol Cell Biol 16, 57–64 (2015).

51. N. C. Baudoin, D. Cimini, A guide to classifying mitotic stages and mitotic defects in fixed cells. Chromosoma 127, 215–227 (2018).

52. K. Krupina, A. Goginashvili, D. W. Cleveland, Scrambling the genome in cancer: causes and consequences of complex chromosome rearrangements. Nat Rev Genet 25, 196–210 (2024).

53. I. Sur, S. Neumann, A. A. Noegel, Nesprin-1 role in DNA damage response. Nucleus 5, 173–191 (2014).

54. I. L. Ivanovska, M. P. Tobin, T. Bai, L. J. Dooling, D. E. Discher, Small lipid droplets are rigid enough to indent a nucleus, dilute the lamina, and cause rupture. J Cell Biol 222 (2023).

55. L. Neahring, N. H. Cho, S. Dumont, Opposing motors provide mechanical and functional robustness in the human spindle. Dev Cell 56, 3006–3018.e3005 (2021).

56. S. H. Phan et al., Cell confinement initiates a delayed but heritable loss of chromosomes. Cell Rep 45, 117053 (2026).

57. B. Deng et al., Oleic Acid Exhibits Anti-Proliferative and Anti-Invasive Activities via the PTEN/AKT/mTOR Pathway in Endometrial Cancer. Cancers (Basel) 15 (2023).

58. E. M. Hatch, A. H. Fischer, T. J. Deerinck, M. W. Hetzer, Catastrophic nuclear envelope collapse in cancer cell micronuclei. Cell 154, 47–60 (2013).

59. S. Nam, O. Chaudhuri, Mitotic cells generate protrusive extracellular forces to divide in three-dimensional microenvironments. Nature Physics 14, 621–628 (2018).

60. K. Hosseini, A. Taubenberger, C. Werner, E. Fischer-Friedrich, EMT-Induced Cell-Mechanical Changes Enhance Mitotic Rounding Strength. Adv Sci (Weinh) 7, 2001276 (2020).

61. L. Perelli et al., Evolutionary fingerprints of epithelial-to-mesenchymal transition. Nature 640, 1083–1092 (2025).

62. N. Ferrandiz, L. Downie, G. P. Starling, S. J. Royle, Endomembranes promote chromosome missegregation by ensheathing misaligned chromosomes. J Cell Biol 221 (2022).

63. L. Champion, S. Pawar, N. Luithle, R. Ungricht, U. Kutay, Dissociation of membrane-chromatin contacts is required for proper chromosome segregation in mitosis. Mol Biol Cell 30, 427–440 (2019).

64. A. L. Schlaitz, J. Thompson, C. C. Wong, J. R. Yates, 3rd, R. Heald, REEP3/4 ensure endoplasmic reticulum clearance from metaphase chromatin and proper nuclear envelope architecture. Dev Cell 26, 315-323 (2013).

65. J. T. Smyth, A. M. Beg, S. Wu, J. W. Putney, Jr., N. M. Rusan, Phosphoregulation of STIM1 leads to exclusion of the endoplasmic reticulum from the mitotic spindle. Curr Biol 22, 1487–1493 (2012).

66. D. Cimini, Merotelic kinetochore orientation, aneuploidy, and cancer. Biochim Biophys Acta 1786, 32–40 (2008).

67. F. Kanwal et al., Risk of Hepatocellular Cancer in Patients With Non-Alcoholic Fatty Liver Disease. Gastroenterology 155, 1828–1837.e1822 (2018).

68. A. Edelstein, N. Amodaj, K. Hoover, R. Vale, N. Stuurman, Computer control of microscopes using µManager, Current Protocols in Molecular Biology (Wiley, 2010), vol. 92.

69. E. Evans, A. Yeung, Apparent viscosity and cortical tension of blood granulocytes determined by micropipet aspiration. Biophys J 56, 151–160 (1989).

70. G. Y. Chen et al., Tension promotes kinetochore-microtubule release by Aurora B kinase. J Cell Biol 220, e202007030 (2021).

